# Mid-level visual statistics, not semantic embeddings, are the right target for EEG image retrieval

**DOI:** 10.64898/2026.12.06.771692

**Authors:** Jaime Delgado Saa, Graeme Moffat, Trent McConaghy

## Abstract

Decoding which image a person is viewing from their EEG is normally posed as aligning the neural response to the embedding of a pretrained vision model, almost always a semantic one such as CLIP. The encoder architecture has received considerable attention; the choice of alignment target, which determines what the encoder is asked to predict, has received much less. We compare ten image representations under a single pipeline in which the brain encoder, the data, the split, the objective and the evaluation are held fixed and only the representation varies. Across two datasets and thirty participants, recorded in different laboratories and with different equipment, representations of mid-level visual structure outperform semantic embeddings by a wide margin. The same pattern holds within one network, where only depth changes: successive stages of an ImageNet-trained ResNet50 improve up to the third and then collapse at the fourth and most semantic stage, which falls below every earlier stage and below CLIP. We also replace the usual contrastive objective with one adapted to repeated trials, treating the repeats of an image as simultaneous positives of a single response, and train on single trials rather than on their average. A representation combining oriented energy, texture statistics and local appearance measurements reaches 87.5 % Top-1 in 200-way zero-shot identification on THINGS-EEG2 and 13.8 % on Alljoined-1.6M, in both cases above the best published results, against 35.2 % for CLIP ViT-bigG/14 measured through the same pipeline. Our results show that a representation combining mid-level visual features, rather than one built around semantics, together with a loss function fitted to the structure of the task, produces a substantial improvement in the ability to retrieve images from EEG.

## 1 Introduction

Interest in brain–computer interfaces has grown rapidly as the hardware needed to record neural activity has become cheaper and more portable, and as machine learning methods have become capable of extracting structure from noisy, high-dimensional recordings. Decoding what a person is seeing is a central problem in the field, as image-based communication has the potential to increase the bandwidth of a brain–computer interface. It is also a well-posed task with an unambiguous ground truth, and progress on it bears directly on restorative, assistive, entertainment and productivity applications.

The modern form of the problem was established with functional magnetic resonance imaging. Kay et al. [6] showed that a natural image a participant was viewing could be identified from the fMRI response among a large set of candidates, establishing identification from brain activity as a tractable task. The arrival of large generative models made reconstruction, rather than identification, feasible: Takagi and Nishimoto [13] and Ozcelik and VanRullen [9] conditioned latent diffusion models on fMRI-derived features, and Scotti et al. [12] combined contrastive alignment with a diffusion prior to reconstruct images from the response of individual participants. These results share a common structure, in which brain activity is mapped into the embedding space of a pretrained vision model and that embedding drives a generator.

fMRI, however, is immobile, expensive and slow, which limits its use outside the laboratory. Electroencephalography has consequently gained traction: it is portable, inexpensive and has millisecond temporal resolution, at the cost of a far lower signal-to-noise ratio and no direct spatial localisation. The release of large, densely sampled EEG datasets of visual responses has made the comparison with fMRI work possible.

Work on EEG has largely inherited the structure established on fMRI. Methods differ in the brain encoder, in whether a model is trained per participant or shared across them, and in the generator, but they agree in aligning EEG to the embedding of a pretrained vision model, most often CLIP [11]. ATM-S [8] aligns EEG to CLIP and drives a guided diffusion pipeline; ENIGMA [7] aligns to CLIP ViT-H/14 with a subject-unified backbone and a small number of per-subject alignment layers, reaching, at the time of its publication, state-of-the-art reconstruction quality on both THINGS-EEG2 and Alljoined-1.6M with a fraction of the parameters of earlier work.

The choice of alignment target has received far less attention than the encoder architecture, although it determines what the encoder is being asked to predict. That the target matters is already visible in the literature. Zheng et al. [17] improve retrieval substantially by fusing two CLIP encoders with the latent of a variational autoencoder, which carries appearance rather than semantics, and Wang et al. [15] report that a fusion of three intermediate CLIP layers is a better target than the final semantic layer. Both observations point in the same direction without stating it directly: the features of a pretrained network that EEG predicts best are not its most semantic ones.

This paper makes that the object of study. We compare ten image representations under a single pipeline, holding the brain encoder, the data, the split, the objective and the evaluation fixed so that only the representation varies. Across two datasets and thirty participants, recorded in different laboratories and with different equipment, the ordering is consistent: representations of mid-level visual structure (oriented energy, texture, colour, coarse layout and scene statistics, computed locally) outperform semantic embeddings by a wide margin. This is not only a difference between unrelated models. Within one network, where the architecture, the training data and the extraction recipe are fixed and only depth changes, the same pattern holds: successive stages of an ImageNet-trained ResNet50 improve monotonically up to the third, then collapse at the fourth and most semantic stage, which falls below every earlier stage and below CLIP. A representation built from mid-level image statistics proposed here reaches 87.5 % Top-1 in 200-way zero-shot identification on THINGS-EEG2, against 35.2 % for CLIP ViT-bigG/14 measured through the same pipeline.

We also depart from the usual training objective. Most EEG decoding methods average the repeats of an image before training, which gives one vector per image and makes the standard single-positive contrastive loss, InfoNCE [14], directly applicable. We instead train on single trials, because single trials are the regime in which a deployed system would have to operate. That choice requires an objective that can accept several trials of the same image at once, and we use one that treats them as simultaneous positives of that image (Section 2.3).

Our contributions are: (i) a controlled comparison of ten image representations for EEG retrieval, on two datasets and two recording systems, showing that mid-level visual features are a better target than semantic embeddings; (ii) a contrastive objective adapted to repeated trials; and (iii) state-of-the-art 200-way zero-shot retrieval on THINGS-EEG2 and Alljoined-1.6M.

## 2 Method

### 2.1 Datasets

In this work we use two datasets, THINGS-EEG2 [3] and Alljoined-1.6M [16]. Both make use of stimuli from the THINGS database [5] under a rapid serial visual presentation (RSVP) paradigm. The datasets match not only images but also timing and train/test splits. The difference is in the number of subjects and the type of amplifier used for recording the brain activity. Alljoined-1.6M uses a consumer-grade EEG amplifier, THINGS-EEG2 a research-grade one.

#### THINGS-EEG2 [3]

- 10 participants, each recorded over four sessions. EEG from a 64-channel EASYCAP arranged in the 10–10 system with a BrainVision actiCHamp amplifier, acquired at 1000 Hz, online filtered 0.1–100 Hz and referenced to Fz. We resample to 250 Hz.
- RSVP: rapid sequences of 20 images. Each sequence opened with 750 ms of blank screen, then each image was presented centrally for 100 ms at a stimulus onset asynchrony of 200 ms, and closed with a further 750 ms of blank screen.
- Orthogonal task: after each sequence participants had up to 2 s to blink and then report by keypress whether a target image had appeared. Targets occurred in 6 sequences per run. A central bull’s-eye fixation target was present throughout. The task is orthogonal to stimulus identity, so it does not confound the decoding.
- Stimuli: the 1,854 THINGS concepts were split pseudo-randomly into 1,654 training and 200 test concepts with no overlap, under the constraint that the 27 higher-level categories keep the same proportion in both partitions.
- Training partition: 1,654×10 = 16,540 image conditions, each presented 4 times. Test partition: 200 × 1 = 200 image conditions, each presented 80 times. 82,160 trials per participant.

#### Alljoined-1.6M [16]

- 20 participants, four sessions each on separate days of roughly two hours. EEG from an Emotiv Flex 2, a 32-channel wireless system with gel-based sintered Ag/AgCl electrodes, acquired at 256 Hz and resampled to 250 Hz.
- Presentation in PsychoPy on a grey background at about 60 cm, subtending 7^*°*^, with a small fixation dot throughout. RSVP timing matches THINGS-EEG2: each image 100 ms followed by a 100 ms blank, a 200 ms stimulus onset asynchrony.
- Orthogonal task: participants detected a “Woody” catch image, about 6 % of presentations, and responded within 2 s at the end of each sequence.
- Stimuli: the same 16,740 THINGS-EEG2 images and the same split, the 200 test images held out, the 16,540 training images divided between sessions 1–2 and 3–4. Roughly 4–5 repetitions of each training image and 80 of each test image, about 83,520 trials per participant, 1.6 million in total.

#### Zero-shot retrieval

Because the 200 test concepts share no object concept with the 1,654 training concepts, no object kind in the test gallery is ever seen during training. The 200-way identification is therefore zero-shot with respect to object concept, not merely to image, and both datasets inherit this property from the same split.

### 2.2 Model architecture

The model diagram is displayed in Figure 1. It is made of two towers, one for the brain signals and one for the images. Both towers map their input into the same embedding space of width *d* = 1,024 by the same two-stage recipe: one linear map without bias, then a residual block of hidden width *h* = 1,024. The objective that ties the two outputs together is described in Section 2.3.

**Figure 1:**
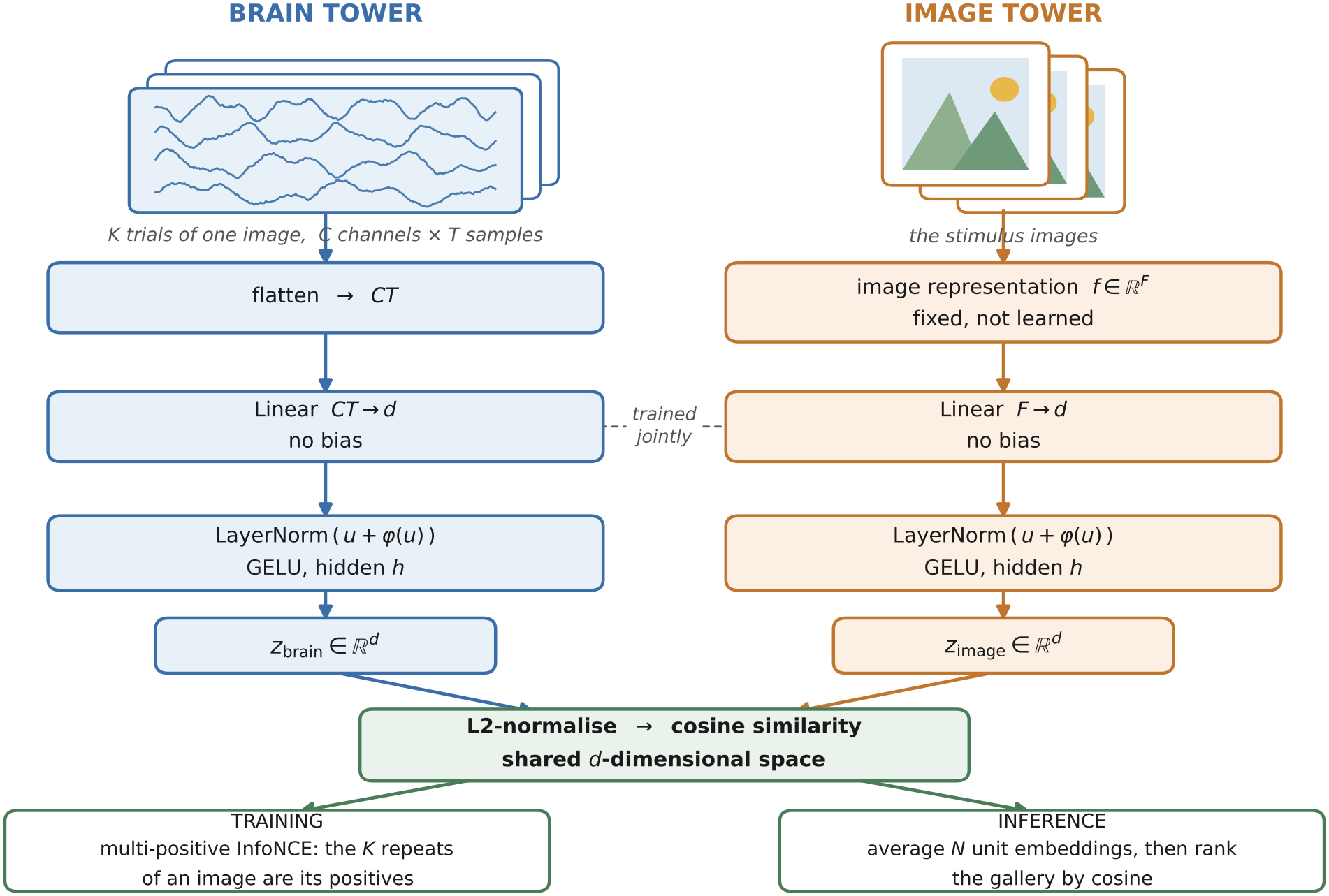
The two towers. An EEG trial of *C* channels by *T* samples is flattened and passed through one bias-free linear map and a residual block; the stimulus is described by a fixed representation *f* ∈ ℝ^*F*^ and passed through a tower of the same shape. Both map into a shared *d*-dimensional space. The towers are trained jointly, so the image tower’s output is a point in a learned space rather than a predicted image embedding. The *K* repeats of an image are all positives for it during training; at inference the unit embeddings of *N* repeats are averaged and the gallery ranked by cosine. The widths *d* and *h* are given in Section 2.2, and *C, T* and *F* in Section 2.4.

#### The residual block

Each tower ends in a two-layer perceptron wrapped in a skip connection and followed by layer normalisation, following Zheng et al. [17]. Using *φ* for the perceptron and *u* for the block’s input,

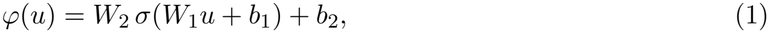

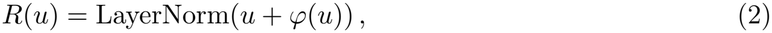

with *W*_1_ ∈ℝ^*h×d*^, *W*_2_ ∈ℝ^*d×h*^, *b*_1_∈ ℝ^*h*^, *b*_2_ ∈ℝ^*d*^, and *σ* the GELU nonlinearity, *σ*(*x*) = *x* Φ(*x*) where Φ is the standard normal cumulative distribution function. Layer normalisation acts across the *d* components of its argument:

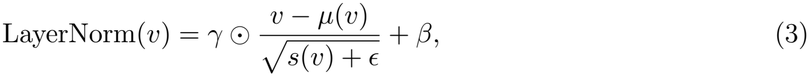

where *µ*(*v*) and *s*(*v*) are the mean and the variance of the entries of *v*, the gain *γ* and shift *β* ∈ ℝ^*d*^ are learned, ⊙ is elementwise multiplication, and *ϵ* = 10^*−*5^ guards the division.

#### Brain tower

A trial is a matrix *X* ∈ℝ^*C×T*^ of *C* channels by *T* samples. It is flattened, projected, and passed through the block:

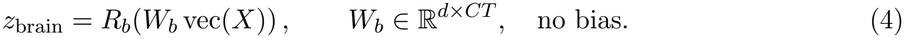

vec(·) stacks channels and time into a single vector of *CT* entries, so the first layer is one dense map in which every channel–timepoint pair has its own weight into each of the *d* outputs.

#### Image tower

An image representation is obtained from each image, a vector *f*∈ ℝ^*F*^ . It is fixed: computed once from the image and never learned, so the tower is the only part that is trained. Which representation, and the alternatives we tested in its place, is the subject of Section 2.4; the tower does not depend on that choice beyond the width *F* . The vector enters through a single bias-free linear map:

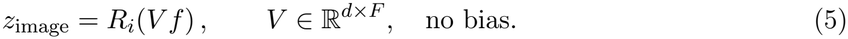

*R*_*b*_ and *R*_*i*_ have separate parameters: the towers share the embedding space, not the weights.

#### Retrieval rule

At test time the *N* available repeats of an image are combined in the embedding space, not in the signal. Each trial is embedded and normalised, the unit embeddings are averaged, and the 200 gallery images are ranked by cosine:

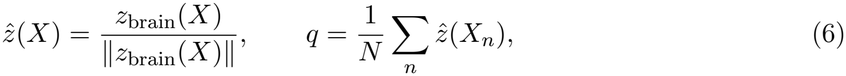

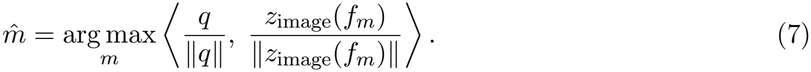

Averaging the signals first and embedding once is a different estimator, and it is inconsistent with the training procedure.

### 2.3 The training objective

We train on single trials. An image is seen several times, those repeats are not interchangeable copies, they are separate noisy draws of the same underlying response, and the objective has to say that all of them belong to the same image without ever asking them to look like each other.

#### Setup

A batch holds *B* images and, for each of them, every trial of that image that the batch contains: *R* trials in total, indexed *r* = 1 … *R*. The assignment *o*(*r*) ∈{1 … *B*} names the image that trial *r* belongs to, and

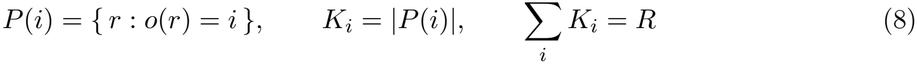

collects the repeats of image *i* present in the batch. Writing 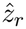 and *ĝ*_*i*_ for the unit-normalised tower outputs of trial *r* and image *i*, the batch of similarities is

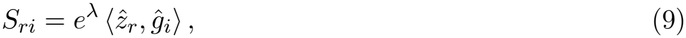

where *λ* is a learned log inverse temperature, initialised at log(1*/*0.07) and clamped to [0, log 100] so that *e*^*λ*^ ∈ [1, 100]. The clamp prevents the collapse an unbounded scale invites early in training. Negatives are the other images and trials of the same batch.

#### The two directions are not the same problem

The objective has two terms, one for each direction in which the match can be scored. *L*_*b→i*_, the *brain-to-image* loss, asks of every trial which of the *B* images in the batch produced it. *L*_*i→b*_, the *image-to-brain* loss, asks of every image which of the *R* trials came from it. Both are minimised, jointly and with equal weight, as their average in (12).

For a trial there is exactly one correct image, so brain to image is ordinary softmax classification over the *B* image columns:

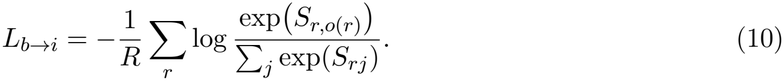

For an image there are *K*_*i*_ correct trials, not one, so image to brain cannot be the same construction. We pool the positives inside the logarithm, which asks the image to place probability mass on the set of its own trials rather than on any particular one:

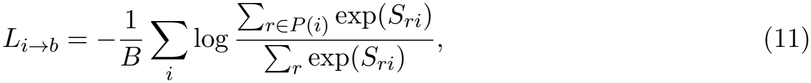

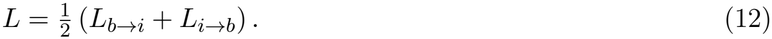

The two terms play different roles. Equation (11) pools the positives of an image inside the logarithm, so it is satisfied when the total mass on *P* (*i*) is high; a single well-placed repeat can account for much of that mass, and the term does not by itself require every repeat to be close to the image. What supervises each trial individually is *L*_*b→i*_, which scores every row against the correct image column. Together they ask that each trial identify its image, while the image is not forced to choose among its own repeats.

Methods that average the repeats before training do not face this question at all: averaging leaves one vector per image and the standard single-positive loss applies unchanged. The construction here is what makes training on unaveraged trials possible, which is what the single-trial evaluation in Section 3 requires.

### 2.4 Architecture details

#### Channel selection

Of the channels each system records we keep *C* = 17, all posterior:

Pz, P1, P2, P3, P4, P5, P6, P7, P8, POz, PO3, PO4, PO7, PO8, Oz, O1, O2

The evoked response to a visual object arises in occipital and ventral visual cortex, and these are the electrodes that sit over it; the rest of the montage is further from the generators of the response we are trying to decode.

#### Trial length

Both datasets are analysed at 250 Hz: THINGS-EEG2 is resampled from its acquisition rate of 1000 Hz, and Alljoined-1.6M was resampled from 256 Hz. Each trial spans 0 to 1 s after stimulus onset, so *T* = 250 samples, and the brain tower receives *CT* = 17 ×250 = 4,250 numbers per trial.

#### Image representation

The representation used throughout is a concatenation of three blocks, *F* = 1,096 dimensions in total.

| Block | What it measures | dims |
|---|---|---|
| V1 | Steerable pyramid, 4 scales × 6 orientations, complex-cell energy \|*c*\|<sup>2</sup> followed by divisive normalisation [1]; pooled on a 3 × 3 grid (216) and over the whole image (24) | 240 |
| PS | First 64 principal components of the 1,126 Portilla–Simoncelli texture statis-tics [10]: correlations among V1 outputs across orientation, scale and position | 64 |
| Standard | 88 statistics on each of the 9 patches: luminance level and histogram, colour, coarse layout, scene statistics, and GLCM texture | 792 |
| Total |  | 1,096 |

Most of the representation is spatial rather than global: 216 of the V1 dimensions and all 792 Standard dimensions are computed per patch, 1,008 in all, against 88 computed on the whole image. Patches are taken row-major from a 224 × 224 crop; the V1 and PS blocks see the image at 256 × 256.

#### PS block is reduced to 64 components

The Portilla–Simoncelli statistics are 1,126 numbers. Used at full width they would make *F* = 2,158, and because *V* is *d* ×*F* the image tower’s first map would grow from 1,122,304 to 2,209,792 parameters, roughly doubling it, so that a single block of the representation would account for more parameters than everything else in that tower combined.

The projection is a decomposition learned from the training images only. The basis is fitted on the training split, stored, and test images are projected through that stored basis.

#### Parameter count

With these values the brain tower has 6,453,248 parameters, 4,352,000 of them in *W*_*b*_ and 2,101,248 in its residual block, and the image tower 3,223,552, 1,122,304 and 2,101,248. With the learned temperature of Section 2.3 the model has 9,676,801 parameters in total. Both residual blocks are the same size because *d* and *h* are shared; the towers differ only in the width of their input.

## 3 Results

We evaluate the proposed method on a 200-way zero-shot identification task. Given EEG recorded while a participant viewed one of the 200 test images, the model ranks all 200 candidates and we report the rank of the correct one. None of the 200 test concepts appears in training (Section 2.1), so no test object kind has been seen before. Chance is 0.5 % Top-1. Results are reported as a function of *N*, the number of test repeats averaged per image under the rule of Equations (6)–(7), and averaged over subjects. Each model is trained once. When *N* is below the number of repeats an image provides, the value reported is the mean over ten prespecified draws of which repeats are averaged, so that it does not depend on one choice of subset; when *N* reaches that number there is a single such set.

### 3.1 Retrieval accuracy

Figure 2 shows accuracy at the largest *N* each dataset admits. On THINGS-EEG2 the model identifies the correct image in 87.5 ±5.1 % of cases at *N* = 80, with 98.5 ±1.1 % Top-5 and 99.5± 0.4 % Top-10. From a single trial it reaches 21.1 % Top-1, forty-two times chance. On Alljoined-1.6M, recorded with a consumer amplifier with a higher noise floor, the same pipeline and the same constants give 13.8 ±8.4 % Top-1, 35.4 ±17.6 % Top-5 and 49.1 ±19.5 % Top-10.

**Figure 2:**
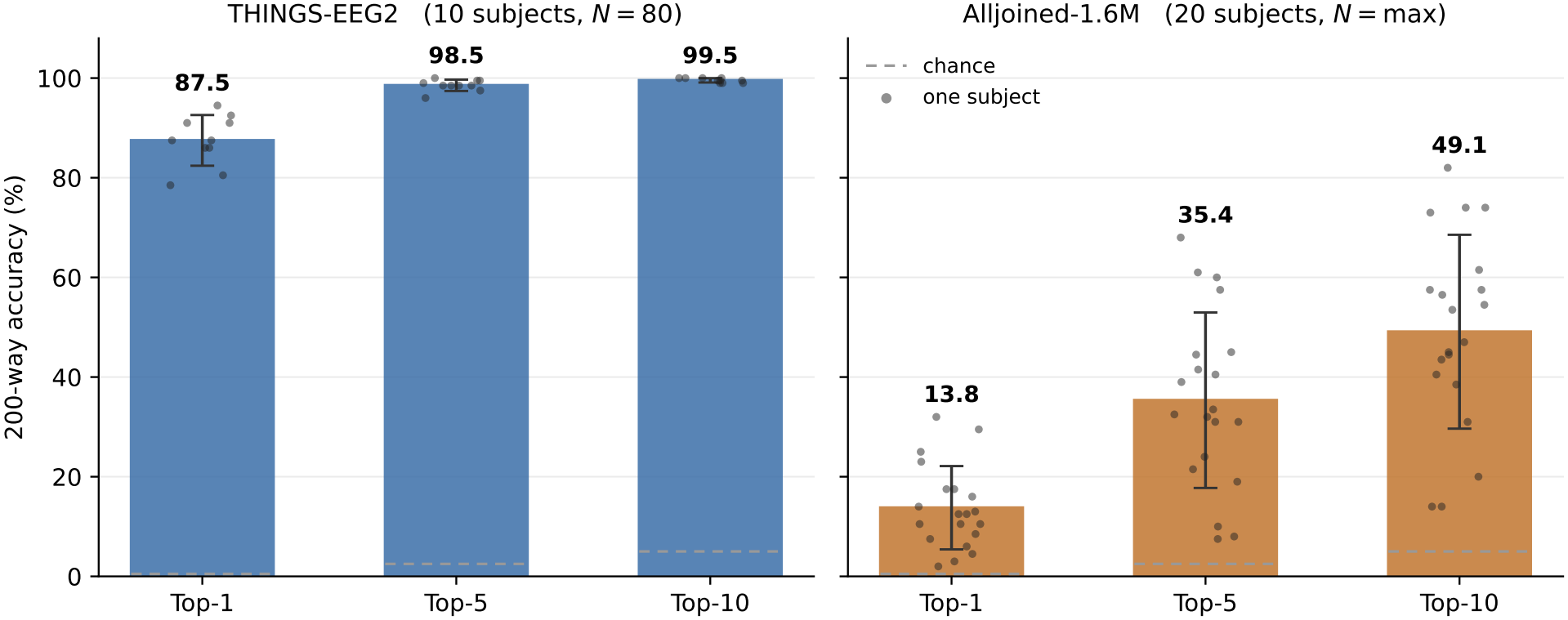
200-way retrieval at the largest number of averaged repeats each dataset admits. Bars give the mean across subjects, error bars one standard deviation across subjects, and each dot is one subject. Dashed lines mark chance, *k/*200. Alljoined-1.6M provides 77 to 84 test repeats per image, so no fixed *N* uses all of them and the column averages every repeat each image has, 81.1 on average. The pipeline and every constant are identical across the two panels, but the datasets differ in participants and recording setup as well as in amplifier, so the gap between them cannot be attributed to hardware alone.

Accuracy grows monotonically with *N* on both datasets and has not saturated at the largest *N* available (Figure 3).

**Figure 3:**
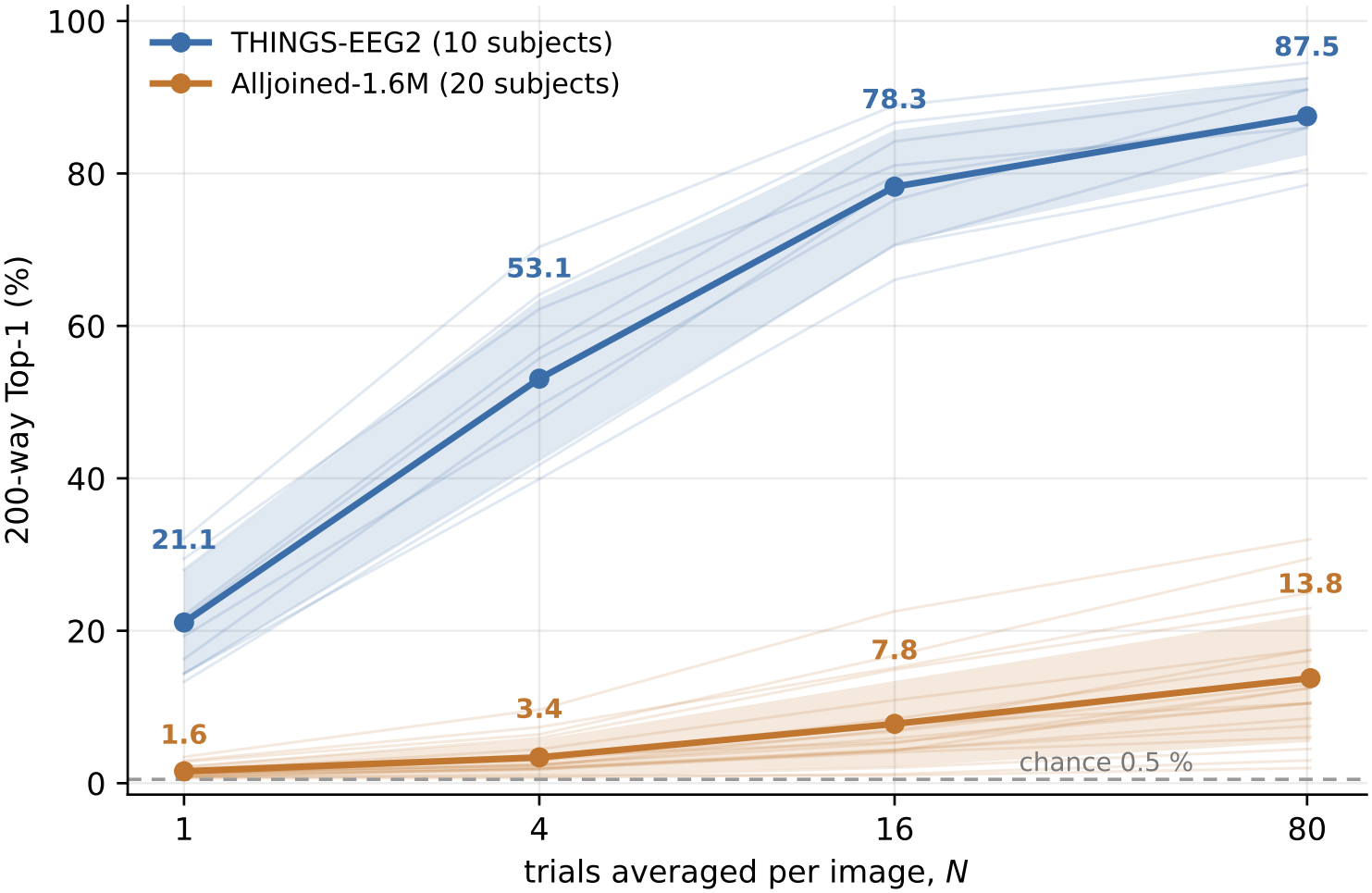
Top-1 accuracy as a function of the number of trials averaged per image. Heavy lines give the mean across subjects, shaded bands one standard deviation, and faint lines individual subjects. The abscissa is logarithmic; the final Alljoined point is placed at its mean repeat count. Neither curve has saturated at the largest *N* available.

Figure 4 shows what the retrieval looks like for individual images. The candidates ranked above or alongside the correct one are not semantic neighbours. A bowl of fruit is displaced by a heap of coffee beans and a dish of mussels, both matches of colour distribution and texture across unrelated categories; a chime retrieves a fork, sandpaper and a bullet, objects that share its elongated bright form and nothing else. The errors are confusions of appearance rather than of category, which is the qualitative counterpart of the comparison in Section 3.2.

**Figure 4:**
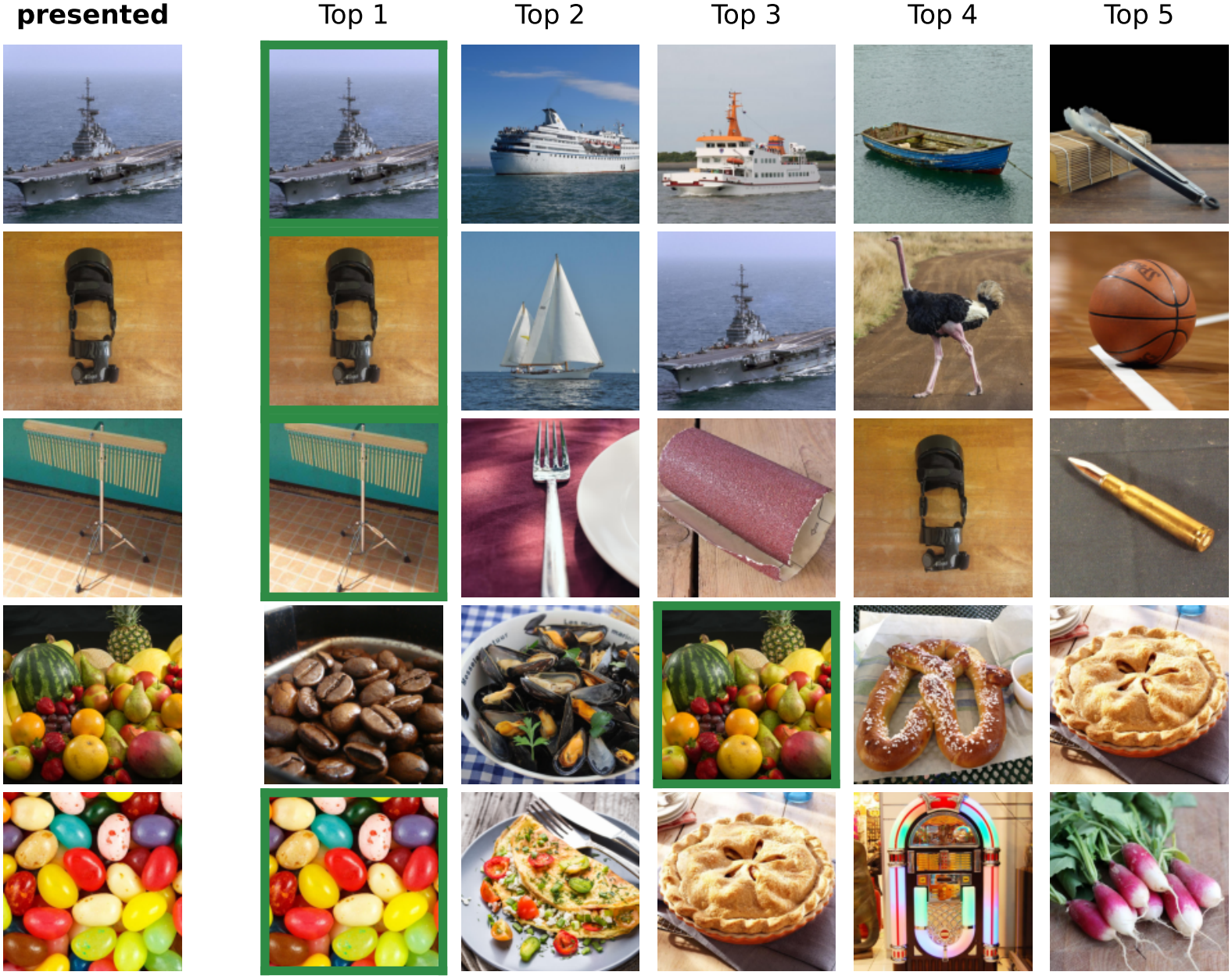
Retrieval for five test images, subject 1 of THINGS-EEG2. The left column is the image the participant viewed; the remaining columns are the five gallery images ranked highest from their EEG, best first. The correct image is outlined in green. Four of the five are correct at rank 1, consistent with this subject’s 87.5 % Top-1 and 99.5 % Top-5. The incorrect candidates share luminance, colour, texture and coarse layout with the presented image rather than its meaning.

The two datasets differ in the dispersion across participants as well as in the mean. On THINGS-EEG2 the ten subjects form a narrow bundle, from 78.5 to 94.5 % Top-1 at *N* = 80. On Alljoined the twenty subjects fan out from 32.0 to 2.0 %, and the three weakest remain close to chance even with every available repeat averaged. Accuracy on Alljoined-1.6M is therefore both lower and far less predictable from participant to participant. The two datasets differ in participants, laboratory and acquisition setup as well as in amplifier, so this contrast describes the two corpora rather than isolating the effect of hardware.

### 3.2 The image representation determines performance

Because the image tower depends on the representation *f* only through its width (Section 2.2), representations can be compared under identical conditions: the same EEG, split, normalisation, objective, stopping rule and evaluation, with only *f* exchanged. Table 1 reports ten such comparisons on both datasets.

**Table 1:** 200-way Top-1 accuracy for ten image representations. Every row uses the same pipeline on the same EEG, with only the representation entering the image tower changed, averaged over subjects (10 for THINGS-EEG2, 20 for Alljoined-1.6M). Chance is 0.5 %. The lower block reports published results for per-subject models evaluated on the same test sets with the same 80 repeats averaged, each annotated with the image embedding it aligns to; those figures come from their authors’ own pipelines and were not measured here. Wang et al. [15] additionally report 86.4 % after CSLS re-scoring of the similarity matrix, a test-time correction applied in none of the other rows. ATM-S does not exceed chance on Alljoined-1.6M: its reported 0.5, 2.0 and 5.0 % Top-1, Top-5 and Top-10 are at or below the chance values of 0.5, 2.5 and 5.0 %.

|  |  | 200-way Top-1 % |  |
| Image representation | dims | THINGS-EEG2 | Alljoined-1.6M |
|  |  | *N* = 80 | *N* = max |
|---|---|---|---|
| **This work: V1 + PS + Standard** | **1,096** | **87.5** | **13.8** |
| Standard only | 792 | 82.0 | 11.2 |
| V1 only | 240 | 34.0 | 6.0 |
| PS only (64 PCs) | 64 | 24.6 | 3.7 |
| Faithful V1+V2 model | 1,406 | 62.6 | 9.2 |
| ResNet50 layer1 | 256 | 53.9 | 8.0 |
| ResNet50 layer2 | 512 | 64.2 | 10.7 |
| ResNet50 layer3 | 1,024 | 74.0 | 12.8 |
| ResNet50 layer4 | 2,048 | 28.2 | 6.8 |
| CLIP ViT-bigG/14 | 1,280 | 35.2 | 6.8 |
| *Published, per-subject models on the same test sets* |  |  |  |
| Fused intermediate layers [15] (three intermediate CLIP layers) | — | 78.1 | — |
| Visual feature fusion [17] (CLIP RN50 + ViT-B/32 + SDXL VAE) | — | 75.7 | — |
| ATM-S [8] (CLIP) | — | 30.2 | 0.5 |
| ENIGMA [7] (CLIP ViT-H/14) | — | 27.6 | 6.0 |

The proposed representation is the most accurate on both datasets. Its three blocks are complementary rather than redundant: the Standard block alone reaches 82.0 %, while the V1 and PS blocks alone reach 34.0 and 24.6 %, so the 5.5-point gain from adding them to the Standard block is not obtainable from either in isolation. A representation built to follow the physiology more faithfully, using V1 energy, the full Portilla–Simoncelli statistics and cone-opponent colour, reaches 62.6 %, an interesting result in itself.

#### Convolutional features

Each stage of an ImageNet-trained ResNet50 [4], spatially mean-pooled, was used in place of *f* . Accuracy rises with depth to the third stage and then falls sharply: 53.9, 64.2,

74.0 and 28.2 % for layers 1 to 4. CLIP ViT-bigG/14, trained to align images with language, reaches 35.2 %, below every convolutional stage except the last. Representations optimised for semantic content are thus systematically worse predictors of the EEG response than generic mid-level features, and the deepest and most semantic stage of the network is the weakest of the four.

This ordering is consistent with the proposed representation. The pooled convolutional stages describe the image by how much of each feature type it contains, without reference to where: they are global summaries of mid-level structure. The Standard block measures luminance, colour, coarse layout, scene statistics and texture, which is the same level of description, and the V1 and PS blocks add oriented energy and its higher-order correlations. That both routes to mid-level description outperform both semantic embeddings and a faithful cortical model indicates that mid-level appearance is the more effective retrieval target under this pipeline. It does not establish that these recordings carry no semantic information, only that a representation built around semantics is the weaker target here.

The proposed representation computes its statistics on a 3× 3 grid rather than over the whole image, and exceeds the best pooled convolutional stage by 13.5 points. The two differ in more than spatial pooling: in the statistics themselves and in how they were obtained. This comparison therefore does not isolate spatial resolution as the cause of the gain.

#### Agreement across datasets

The ordering of the ten representations is strongly correlated across the two datasets (Spearman *ρ* = 0.95, *p <* 10^*−*4^, computed on the unrounded accuracies), on disjoint participants and different equipment. The same representations are therefore the more effective targets in both corpora. Two groups change order. The Standard block and the third ResNet50 stage exchange second and third place, and CLIP, the V1 block and the fourth ResNet50 stage reorder among themselves; these last three span 0.8 points on Alljoined.

#### Published methods

The lower block of Table 1 places these results against methods evaluated on the same test sets with the same 80 repeats averaged, each aligning EEG to a semantic embedding. The present model reaches 87.5 % on THINGS-EEG2 and 13.8 % on Alljoined-1.6M, above every published figure on both. The two strongest published results are the ones that depart from a final semantic embedding: Wang et al. [15] fuse three intermediate CLIP layers and reach 78.1 %, where their best single layer, chosen per participant, gives 73.6 %. Zheng et al. [17] fuse two CLIP encoders with a variational autoencoder latent, which carries appearance rather than semantics, and reach 75.7 %. The methods aligning to a final CLIP embedding alone reach 30.2 and 27.6 % on THINGS-EEG2, and on Alljoined-1.6M ATM-S does not exceed chance at all. The ordering within the published literature therefore follows the same pattern as the controlled comparison above.

## 4 Conclusion

Two choices account for the results reported here. The first is the objective. A set of repeated trials of one image is not a set of distinct examples to be told apart; it is several noisy observations of a single response. Averaging them away before training, as is common, removes the question but also removes the single-trial regime we set out to measure. Taking them instead as simultaneous positives of one image, and training on single trials rather than on their average, matches the loss to the way the data were collected and preserves the single-trial regime in which the model must eventually operate.

The second is the target. Under a pipeline in which nothing but the image representation varies, mid-level visual statistics outperform semantic embeddings on both datasets, by margins far larger than the spread across subjects. The same ordering appears inside a single pretrained network, where successive stages of a ResNet50 improve up to the third and then collapse at the fourth and most semantic one, and it is preserved across two corpora recorded with different equipment, in different laboratories, from different participants. Under this pipeline the more effective target is appearance rather than semantics: oriented energy, texture, colour and coarse layout. We take this as evidence about which targets are useful for retrieval from these recordings, not as evidence that the recordings lack semantic content.

This conclusion is specific to retrieval, and it raises the question it does not answer. Identifying an image among candidates requires only a signature that separates it from the alternatives, and mid-level statistics supply one. Reconstruction requires a representation a generator can be conditioned on, and the appearance statistics that make retrieval work are not obviously sufficient for that: a generator driven by them would have the right texture, colour and layout without any guarantee about the object depicted. Whether the best target for reconstruction is the same as the best target for retrieval, some combination of the two, or a representation that separates appearance from identity, remains open.

## Appendix

### A Per-subject results

Tables 2 and 3 give the retrieval accuracy of every participant. The dispersion across participants is markedly larger on Alljoined-1.6M than on THINGS-EEG2.

**Table 2:** Per-subject 200-way retrieval on THINGS-EEG2. Chance is 0.5 % Top-1, 2.5 % Top-5 and 5.0 % Top-10.

|  | Top-1 % |  |  |  | at *N*=80 |  |
| Subject | *N*=1 | *N*=4 | *N*=16 | *N*=80 | Top-5 | Top-10 |
|---|---|---|---|---|---|---|
| S01 | 19.3 | 47.6 | 78.4 | 87.5 | 99.5 | 100.0 |
| S02 | 16.3 | 49.5 | 76.5 | 91.0 | 99.0 | 100.0 |
| S03 | 21.6 | 55.7 | 79.6 | 87.5 | 99.5 | 100.0 |
| S04 | 14.4 | 39.9 | 66.0 | 78.5 | 96.0 | 99.0 |
| S05 | 14.3 | 42.4 | 70.6 | 80.5 | 98.5 | 99.5 |
| S06 | 22.1 | 57.1 | 84.2 | 91.0 | 100.0 | 100.0 |
| S07 | 29.4 | 62.2 | 81.0 | 86.0 | 97.5 | 99.0 |
| S08 | 32.1 | 70.3 | 88.9 | 94.5 | 98.5 | 99.5 |
| S09 | 13.3 | 41.8 | 70.7 | 86.0 | 98.5 | 99.0 |
| S10 | 28.0 | 64.1 | 86.6 | 92.5 | 98.5 | 99.5 |
| Mean | 21.1 | 53.1 | 78.3 | 87.5 | 98.5 | 99.5 |
| SD | 6.8 | 10.5 | 7.4 | 5.1 | 1.1 | 0.4 |

**Table 3:** Per-subject 200-way retrieval on Alljoined-1.6M. Chance is 0.5 % Top-1, 2.5 % Top-5 and 5.0 % Top-10.

|  | Top-1 % |  |  |  | at *N*=max |  |
| Subject | *N*=1 | *N*=4 | *N*=16 | *N*=max | Top-5 | Top-10 |
|---|---|---|---|---|---|---|
| S01 | 0.9 | 3.5 | 5.4 | 10.5 | 32.5 | 47.0 |
| S02 | 3.4 | 9.7 | 22.5 | 32.0 | 68.0 | 82.0 |
| S03 | 2.2 | 5.9 | 14.9 | 23.0 | 60.0 | 74.0 |
| S04 | 1.2 | 2.4 | 5.9 | 10.5 | 31.0 | 44.5 |
| S05 | 1.8 | 3.0 | 8.5 | 16.0 | 33.5 | 53.5 |
| S06 | 2.8 | 6.4 | 16.8 | 29.5 | 61.0 | 74.0 |
| S07 | 1.1 | 1.8 | 4.2 | 12.5 | 31.0 | 43.5 |
| S08 | 0.9 | 1.8 | 4.0 | 6.0 | 19.0 | 31.0 |
| S09 | 0.7 | 0.7 | 1.2 | 3.0 | 7.5 | 14.0 |
| S10 | 1.9 | 3.6 | 7.7 | 10.5 | 40.5 | 57.5 |
| S11 | 0.8 | 0.9 | 2.1 | 4.5 | 10.0 | 20.0 |
| S12 | 1.5 | 2.3 | 7.0 | 14.0 | 41.5 | 56.5 |
| S13 | 1.5 | 3.0 | 6.8 | 13.0 | 39.0 | 54.5 |
| S14 | 3.0 | 7.3 | 15.2 | 25.0 | 57.5 | 73.0 |
| S15 | 1.4 | 2.5 | 5.3 | 12.5 | 32.0 | 45.0 |
| S16 | 1.3 | 2.1 | 4.4 | 7.5 | 21.5 | 40.5 |
| S17 | 0.9 | 1.9 | 4.3 | 8.5 | 24.0 | 38.5 |
| S18 | 1.6 | 4.5 | 10.9 | 17.5 | 45.0 | 61.5 |
| S19 | 0.8 | 1.0 | 1.0 | 2.0 | 8.0 | 14.0 |
| S20 | 1.6 | 3.3 | 7.5 | 17.5 | 44.5 | 57.5 |
| Mean | 1.6 | 3.4 | 7.8 | 13.8 | 35.4 | 49.1 |
| SD | 0.8 | 2.3 | 5.6 | 8.4 | 17.6 | 19.5 |

**Table 4:** Training and evaluation hyperparameters.

|  |  |
|---|---|
| Embedding width *d* | 1,024 |
| Residual hidden width *h* | 1,024 |
| Nonlinearity | GELU |
| Temperature at initialisation 1/*e*<sup>*λ*</sup> | 0.07 |
| Temperature clamp | *e*<sup>*λ*</sup> ∈ [1, 100] |
| Optimiser | AdamW |
| Learning rate | 5 × 10<sup>−4</sup> |
| Weight decay | 10<sup>−2</sup> |
| Schedule | linear warmup then cosine decay |
| Warmup | 10 steps |
| Batch | 1,024 images, with all repeats of each |
| Maximum epochs | 100 |
| Early stopping | validation 2-way, patience 15 |
| Validation split | 10 % of the 1,654 training concepts, held out whole |
| Test repeat draws | 10 per *N* below the available repeat count |

### B The image representation

The representation is the concatenation of three blocks, *F* = 1,096 dimensions (Section 2.4).

#### V1, 240 dimensions

A steerable pyramid with 4 scales and 6 orientations is applied to the luminance channel of the image at 256 ×256. Complex-cell energy |*c*| ^2^ is followed by divisive normalisation, each unit divided by the energy pooled across orientations at its own scale and location [1]. The result is pooled on a 3 × 3 grid (4 × 6 × 9 = 216) and over the whole image (4 × 6 = 24).

#### PS, 64 dimensions

The 1,126 Portilla–Simoncelli texture statistics [10], which Freeman and Simoncelli [2] use as a model of mid-ventral processing, are computed on the same 256 ×256 luminance image and reduced to their first 64 principal components. The basis is fitted on the training images only and stored, and test images are projected through the stored basis.

#### Standard, 792 dimensions

88 statistics are computed on each of the 9 patches of a 3 × 3 grid taken row-major from a 224 × 224 crop. The 88 are:

- **Luminance (12)**. Mean, RMS contrast, skewness, kurtosis, and an 8-bin luminance histogram.
- **Colour (24)**. CIELAB *a* and *b* mean and standard deviation, mean chroma, mean and standard deviation of saturation, colourfulness, an 8-bin hue histogram, and the fraction of pixels falling in each of eight colour categories (black, white, grey, red, yellow, green, blue, magenta).
- **Texture, GLCM (8)**. Contrast, homogeneity, energy and correlation of the grey-level co-occurrence matrix, at two offsets.
- **Layout (24)**. Mean luminance on a 4 × 4 sub-grid of the patch (16), and mean CIELAB *a* and *b* on a 2 × 2 sub-grid (8).
- **Scene and object statistics (20)**. Foreground fraction, centre-to-border luminance and colour ratios, background uniformity, blur measured by the variance of the Laplacian, the centre-to-border blur ratio, clutter as the log number of connected components, left–right and top–bottom symmetry, luminance entropy, fractal dimension, the fraction of near-white and of saturated pixels, centre-weighted contrast, the centroid and spread of the edge map in *x* and *y*, the ratio of global to local contrast, and an object-size proxy.

Two further families were computed and deliberately excluded: spatial-frequency and gradient statistics, which the V1 block already measures and which were worse when included.

### C Hyperparameters

All values are identical for both datasets and for every representation in Table 1; none was tuned per dataset or per arm.

## References

[1] Matteo Carandini and David J. Heeger. Normalization as a canonical neural computation. Nature Reviews Neuroscience, 13(1):51–62, 2012. doi: 10.1038/nrn3136.

[2] Jeremy Freeman and Eero P. Simoncelli. Metamers of the ventral stream. Nature Neuroscience, 14(9):1195–1201, 2011. doi: 10.1038/nn.2889.

[3] Alessandro T. Gifford, Kshitij Dwivedi, Gemma Roig, and Radoslaw M. Cichy. A large and rich EEG dataset for modeling human visual object recognition. NeuroImage, 264:119754, 2022. doi: 10.1016/j.neuroimage.2022.119754.

[4] Kaiming He, Xiangyu Zhang, Shaoqing Ren, and Jian Sun. Deep residual learning for image recognition. In IEEE Conference on Computer Vision and Pattern Recognition (CVPR), pages 770–778, 2016. doi: 10.1109/CVPR.2016.90.

[5] Martin N. Hebart, Adam H. Dickter, Alexis Kidder, Wan Y. Kwok, Anna Corriveau, Caitlin Van Wicklin, and Chris I. Baker. THINGS: A database of 1,854 object concepts and more than 26,000 naturalistic object images. PLoS ONE, 14(10):e0223792, 2019. doi: 10.1371/journal.pone.0223792.

[6] Kendrick N. Kay, Thomas Naselaris, Ryan J. Prenger, and Jack L. Gallant. Identifying natural images from human brain activity. Nature, 452(7185):352–355, 2008. doi: 10.1038/nature06713.

[7] Reese Kneeland, Wangshu Jiang, Ugo Bruzadin Nunes, Paul S. Scotti, Arnaud Delorme, and Jonathan Xu. ENIGMA: EEG-to-image in 15 minutes using less than 1% of the parameters. arXiv preprint 2602.10361, 2026.

[8] Dongyang Li, Chen Wei, Shiying Li, Jiachen Zou, and Quanying Liu. Visual decoding and reconstruction via EEG embeddings with guided diffusion. In Advances in Neural Information Processing Systems (NeurIPS), 2024. 2403.07721.

[9] Furkan Ozcelik and Rufin VanRullen. Natural scene reconstruction from fMRI signals using generative latent diffusion. Scientific Reports, 13:15666, 2023. doi: 10.1038/s41598-023-42891-8.

[10] Javier Portilla and Eero P. Simoncelli. A parametric texture model based on joint statistics of complex wavelet coefficients. International Journal of Computer Vision, 40(1):49–71, 2000. doi: 10.1023/A:1026553619983.

[11] Alec Radford, Jong Wook Kim, Chris Hallacy, Aditya Ramesh, Gabriel Goh, Sandhini Agarwal, Girish Sastry, Amanda Askell, Pamela Mishkin, Jack Clark, Gretchen Krueger, and Ilya Sutskever. Learning transferable visual models from natural language supervision. In International Conference on Machine Learning (ICML), volume 139 of PMLR, pages 8748–8763, 2021.

[12] Paul S. Scotti, Atmadeep Banerjee, Jimmie Goode, Stepan Shabalin, Alex Nguyen, Ethan Cohen, Aidan J. Dempster, Nathalie Verlinde, Elad Yundler, David Weisberg, Kenneth A. Norman, and Tanishq Mathew Abraham. Reconstructing the mind’s eye: fMRI-to-image with contrastive learning and diffusion priors. In Advances in Neural Information Processing Systems (NeurIPS), 2023. 2305.18274.

[13] Yu Takagi and Shinji Nishimoto. High-resolution image reconstruction with latent diffusion models from human brain activity. In IEEE/CVF Conference on Computer Vision and Pattern Recognition (CVPR), pages 14453–14463, 2023.

[14] Aäron van den Oord, Yazhe Li, and Oriol Vinyals. Representation learning with contrastive predictive coding. arXiv preprint 1807.03748, 2018.

[15] Minyi Wang, Zhenqin Wu, and Rihui Li. EEG-based visual retrieval and reconstruction: From neurally visible optimal layer to hierarchical diffusion generation. arXiv preprint 2609.02582, 2026.

[16] Jonathan Xu, Ugo Bruzadin Nunes, Wangshu Jiang, Samuel Ryther, Jordan Pringle, Paul S. Scotti, Arnaud Delorme, and Reese Kneeland. Alljoined-1.6M: A million-trial EEG-image dataset for evaluating affordable brain-computer interfaces. arXiv preprint 2508.18571, 2025.

[17] Jiawen Zheng, Haonan Jia, Ming Li, Yuhui Zheng, Yufeng Zeng, Yang Gao, and Chen Liang. Learning brain representation with hierarchical visual embeddings. arXiv preprint 2602.07495, 2026.

